# Heat of the moment: Cascading effects of short-term temperature variation on flower-microbe-bee interactions

**DOI:** 10.64898/2026.12.05.771646

**Authors:** Kendra N. Edge, Oscar V. Peterson, Kris W. Lopez, Kelechi J. Ngene, Savannah L. McCabe, Tyson A. Holifield, Joaquin B. Londres, Nivetha Umapriya Srinivasan, Avery L. Russell

## Abstract

- Effects of climate change on ecological interactions are often mediated by microbial associates.
- Bacteria and yeast ubiquitously associated with flowers frequently modify plant-pollinator interactions, but how variation in environmental temperature affects these tripartite interactions is poorly understood.
- We conducted two laboratory experiments to assess how short-term changes in temperature directly affect microbial associates of flowers and how indirect effects of temperature change subsequently affect flower-bee interactions.
- In the first experiment, we characterized how a temperature gradient (20-40°C) affects interactions within artificial nectar between pollen and common, taxonomically diverse nectar yeast and bacteria (by stimulating bursting of pollen and release of amino acids).
- In the second experiment, we selected microbial taxa that had shown temperature-dependent interactions with pollen and tested whether bumble bee artificial flower preference and flower fidelity were most affected when bursting of pollen peaked.
- Half the nectar microbial taxa showed temperature-dependent interactions with pollen, although patterns differed substantially among taxa.
- Temperature-dependent pollen-microbe interactions affected bee flower preference and flower fidelity, although patterns differed among microbial taxa and did not strongly mirror expected differences in pollen bursting.
- Results suggest short-term changes in environmental temperature are likely to significantly modify flower-microbe-pollinator interactions, with potential consequences for bee and plant fitness.

## INTRODUCTION

Ecological interactions are often shaped by the cascading effects of anthropogenic climate change (Bahlai et al. 2021; Menden-Deuer et al. 2023; Cotta et al. 2026). For instance, declines in snowpack can increase soil microbial activity year-round, resulting in increased release of organic nitrogen and corresponding shifts in plant growth and diversity (Isobe et al. 2026). Similarly, rising freshwater temperatures can result in more favorable conditions for cyanobacterial blooms, which in turn degrades water quality for aquatic and terrestrial animals and modifies ecosystem services (Wang et al. 2021; Khattak et al. 2026). Plant-pollinator interactions are essential to the reproduction of most flowering plant species (Ollerton et al. 2011; Tong et al. 2023) and these interactions are expected to be particularly vulnerable to anthropogenic changes in environmental temperature (Trunschke et al. 2026). Yet plant-pollinator interactions are often tripartite, with flower-associated microbes playing a crucial role in modifying flower sensory cues, signals, and food rewards (e.g., nectar) that affect pollinator decisions (Rebolleda-Gomez et al. 2019; Cullen et al. 2021; Steffan et al. 2024). In fact, yeast and bacteria are diverse and abundant members of nectar microbial communities (Herrera et al. 2008; Vanette & Fukami 2018; Martin et al. 2022; Quevedo-Caraballo et al. 2025). Nectar yeast and bacteria readily metabolize nectar carbohydrates and other nutrients (Brysch-Herzberg 2004; Fridman et al. 2011), producing compounds that may attract or repel pollinators (Álvarez-Pérez et al. 2019; Vanette 2020). Because microbial metabolic processes are highly sensitive to environmental temperature (Tucker & Fukami 2014; Russell & McFrederick 2022a), variation in environmental temperature likely substantially affects whether and how nectar microbes modify plant-pollinator interactions (Vanette 2020; Russell & McFrederick 2022a; Cecala et al. 2025; Afagwu et al. 2026). Nonetheless, how effects of temperature propagate through plant-microbe-pollinator interactions is scarcely understood (see Crowley & Russell 2021; Russell & McFrederick 2022a,b).

Whether bacteria and yeast living in floral nectar can interact with flower-visiting pollinators depends on the products of microbial metabolism (Vanette 2020; Francis et al. 2021). Floral nectar consists primarily of sugars and some micronutrients, but the concentration of amino acids in nectar is low (Martin et al. 2022; Nicolson 2022). As a result, microbial metabolism is often thought to be constrained by access to amino acids within nectar (Rering et al. 2020; Vanette 2020; Sanchez et al. 2025). How then do microbes living in nectar acquire enough amino acids for their metabolic processes? Wind and the movement of pollinators frequently dislodge amino acid rich pollen grains into nectar (Herrera 2017), which could facilitate the use of these nutrients by nectar microbes (Pozo & Jacquemyn 2019; Nicolson 2022; Martin et al. 2022). However, pollen amino acids are encased within an extremely durable sporopollenin exine wall and thus these nutrients are not readily accessible to nectar bacteria or yeast (Mackenzie et al. 2015; Christensen et al. 2021; Crowley & Russell 2021). While some strains of nectar bacteria stimulate pollen grains to pseudogerminate or burst, thereby releasing their contents (Eiskowitch et al. 1990; Christensen et al. 2021; Quevedo-Caraballo et al. 2025; Ekemezie et al. 2025; Kato et al. 2026), taxonomic variation in microbe-pollen interactions within nectar is virtually unexplored (Martin et al. 2022).

Variation among nectar microbial taxa in their capacity to degrade pollen defenses and metabolize pollen nutrients likely also depends on environmental temperature (Christensen et al. 2021). All else being equal, nectar bacteria generally have faster metabolisms than nectar yeast (Vanette 2013; Quevedo-Caraballo et al. 2025), which could enable nectar bacteria to more quickly produce metabolic products that cause pollen to release nutrients. In addition, temperature optima for nectar-associated microbes often vary among taxa (Russell & McFrederick 2022a,b; Quevedo-Caraballo et al. 2025). In fact, overall, nectar yeast tend to perform better at higher temperatures than nectar bacteria (Pozo et al. 2014; Sharaby et al. 2020; Cecala et al. 2025). Additionally, nectar and especially sugar-rich stigmatic secretions often serve as a germination medium for conspecific pollen grains (Rejón et al. 2014; Mishal & Eisikowitch 2022). Thus, even microbial taxa incapable of stimulating the bursting of pollen grains might gain access to some amino acids via naturally germinating pollen grains. Because these pollen germination processes also have temperature optima (e.g., Hedhly et al. 2005; Zebro et al. 2023; Liu et al. 2023), the relative occurrence of pollen-microbe interactions likely varies with nectar temperature.

Microbes living within floral nectar rewards are often predicted to shape pollination outcomes via effects on pollinator decision making (Vannette et al. 2013; Herrera et al. 2013; Pozo et al. 2015). For instance, pollinators frequently avoid landing on flowers whose nectar is contaminated with noxious bacteria (Vannette et al. 2013; Good et al. 2014; Vannette & Fukami 2016), which presumably reduces opportunities for pollen acquisition and transfer among conspecific flowers (e.g., Schaefer & Irwin 2014). Similarly, foraging pollinators might alter their movement among flowers when encountering microbes within nectar. For instance, pollinators might make fewer sequential visits among conspecific flowers (i.e., reduced floral fidelity) inoculated with noxious microbes, thereby resulting in lower quality of pollination due to increased transfer of heterospecific pollen (Francis et al. 2021). Consequently, we should expect microbially-mediated effects on pollinator behavior to be strongest when nectar microbes are the most metabolically active (Figure 1). Given that environmental temperature and pollen processes that enable access to nutrients within nectar are expected to interact to shape microbial metabolism (Christensen et al. 2021; Crowley & Russell 2021), we hypothesize that pollinator decision making should reflect the outcome of temperature-mediated pollen-microbe interactions.

**Figure 1.**
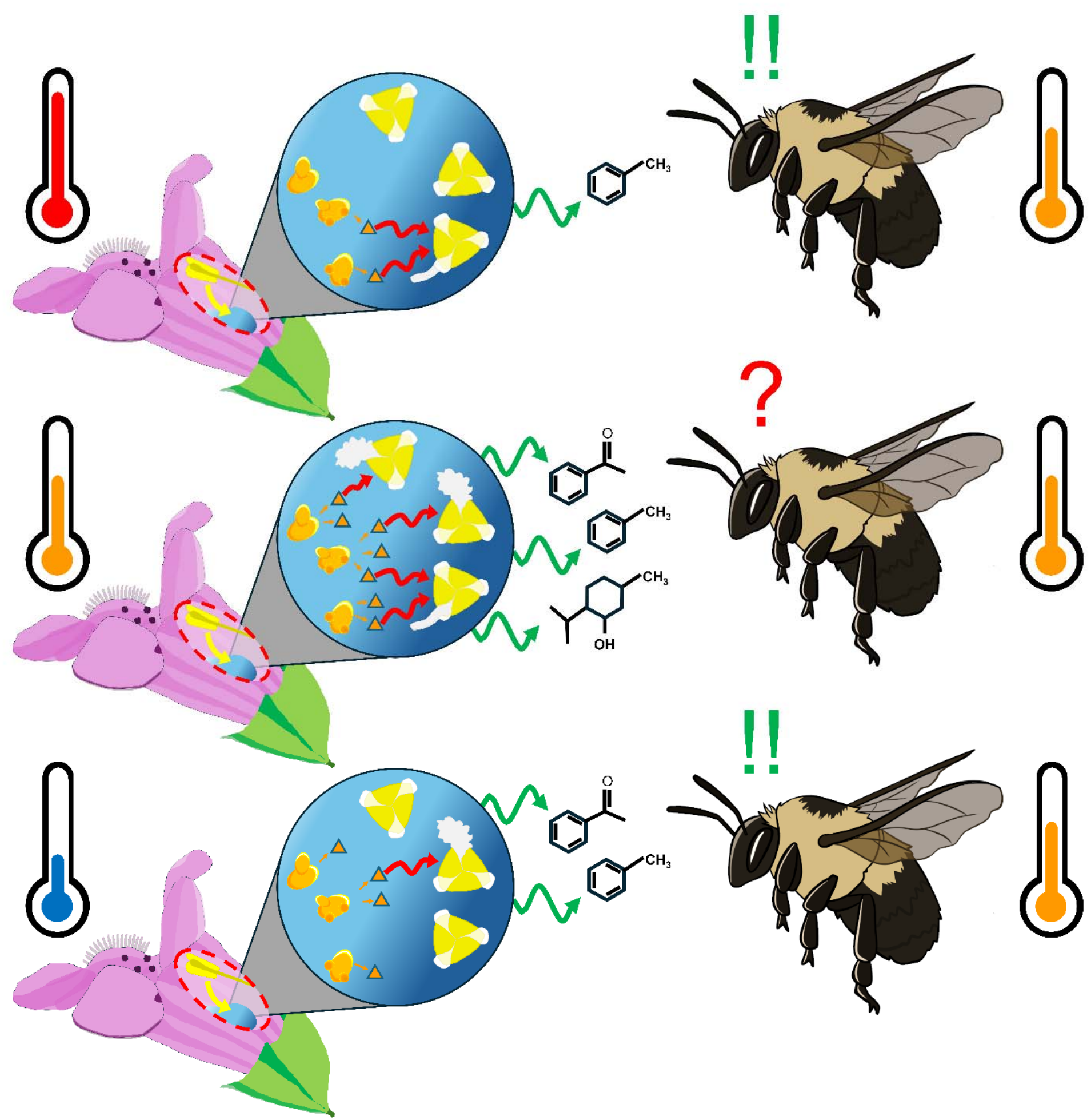
Conceptual diagram illustrating the rationale and primary hypothesis tested in this study. Pollen frequently falls from the stamens into the nectar (shown within the flower cut-away), within which nectar microbes such as bacteria and yeast are common. Nectar microbes (here, budding yeast in orange) may produce metabolites (orange triangles) that stimulate (red arrows) pollen grains (triangular yellow structures) to burst or pseudogerminate (large irregular white elements extruding from the pollen grains). Short-term changes in environmental temperature may alter microbial metabolism and thus bursting of pollen grains. We thus hypothesize that when temperature increases access to pollen amino acids by nectar microbes, it will result in enhanced production of compounds (green arrows) that, even after environmental temperature has returned to its baseline, elicit the strongest responses from nectar foraging bumble bees to flowers. Bee illustration by Annaliese Novinger.

In this laboratory study, we therefore experimentally assessed how short-term changes in environmental temperature affect pollen-microbe interactions within nectar, and the consequences of these changes for flower-pollinator interactions (Figure 1). To accomplish this, we conducted two experiments: in the first experiment we characterized the capacity of taxonomically diverse and commonly occurring nectar bacteria and yeast to burst pollen grains incubated along a temperature gradient (from 20° – 40°C); in the second experiment, for microbial taxa that showed temperature-dependent interactions with pollen, we determined the subsequent effects of the temperature gradient during nectar incubation on bumble bee (*Bombus impatiens*) flower preferences and floral fidelity that took place in behavioral trials at a constant temperature. We predicted that how incubation temperature affected capacity to burst pollen grains would vary among microbial taxa and that yeasts would generally show greater activity at relatively higher environmental temperatures than bacteria. We also predicted that the strongest effects of pollen-microbe interactions on bee foraging preference and floral fidelity would occur when temperature optima for microbial metabolism and pollen bursting aligned.

## MATERIALS and METHODS

### Study summary

We conducted two complementary experiments. In the first experiment, we assessed how environmental temperature influenced pollen-microbe interactions within nectar. In separate treatments, we tested how each of six microbial taxa that commonly occur in nectar (three yeast and three bacterial taxa) affected bursting of live pollen relative to controls in which only pollen was present within artificial nectar. Microbe-pollen-nectar solutions were incubated for one hour at one of five temperatures (20, 25, 30, 35, or 40°C) and then examined under 400× magnification to count the proportion of burst pollen grains relative to within no-microbe controls. In the second experiment, we assessed how the incubation temperature of nectar inoculated with pollen and microbes influenced foraging decisions of initially flower-naïve bumble bees that took place during behavioral trials at constant temperature. For this experiment, we selected only microbial taxa that had shown temperature-dependent effects on pollen bursting in experiment 1 (one yeast and two bacterial taxa). First, sterile nectar and nectar inoculated with microbes and pollen were incubated for one hour at one of three temperature treatments (20, 30, or 40°C). Next, we characterized how bees foraged within an array composed of two types of flowers: those with the sterile nectar and those with nectar inoculated with microbes and pollen (all previously receiving one of the three temperature treatments). Flower types were distinguishable in terms of their color, to enable bees to associate flower color with nectar type. We characterized effects on bee foraging decisions for each flower type, as well as for the pattern of bee visits across flower types. Details of system and protocol follow.

### Experiment 1: Does environmental temperature influence pollen-microbe interactions within nectar?

To test how environmental temperature influenced pollen-microbe interactions within nectar, we selected six microbial taxa (hereafter ‘strains’) commonly isolated from floral nectar (Álvarez-Pérez & Herrera 2013; de Vega et al. 2017; Álvarez-Pérez et al. 2019, 2024; Gonçalves et al. 2020; Todorov et al. 2024): three bacteria (*Acinetobacter nectaris*, *Lactobacillus timberlakei*, and *Pseudomonas lutea*) and three yeast (*Metschnikowia reukaufii*, *Candida bombicola*, and *Wickerhamiella nectarea*). At least two of these strains are known to interact with pollen in nectar (Eisikowitch et al. 1990; Christensen et al. 2021; Ekemezie et al. 2025). Strains were acquired from the Northern Regional Research Laboratory (NRRL, Peoria, Illinois) or from stocks originally isolated from the nectar of *Epilobium angustifolium* and *Streptanthus tortuosus* (isolated by N. Cullen).

To grow yeast, we used sterile YM + 2% fructose (in 1 L sterile deionized water: 3 g each yeast and malt extracts, 5 g peptone, 10 g glucose) and to grow bacteria (aside from *L. timberlakei*, which was grown in YM + 2% fructose) we used R-2A broth (Himedia Laboratories, PA). All microbial strains were grown in a shaker for 48 hours at 30 °C and 260 RPM, from parent stock stored at –80 °C in 25% glycerol. We created a growth curve for each strain by counting microbes via hemocytometer at 400× (ACCU-SCOPE 3000-LED microscope, Commack, NY) at progressively greater optical densities, measured via spectrophotometer (Thermo Scientific NanoDrop 200c Spectrophotometer, Wilmington, DE, USA). We used growth curves to adjust microbial densities to ecologically realistic values (4 x 10^4^ yeast cells/µL and 1.2 x 10^6^ bacterial cells/µL in floral nectar; Álvarez-Pérez et al. 2019). To purge media, strains were then transferred to separate 1.5 mL sterile microcentrifuge tubes and put through 2 rounds of centrifuging (10,000 RPM for 10 min) and substitution and elimination with sterilized 40% sucrose solution (w/v), a concentration typical of floral nectar inhabited by microbes (Martin et al. 2022; Nicolson 2022). Following purging, we added approximately 116 live pollen grains per µL (commercially available frozen cherry pollen, *Prunus avium*; Pollen Collection and Sales; Lemon Cove, CA) to each microbe-nectar solution (the mean concentration of pollen in the nectar of live flowers; Herrera 2017). Flowers of *P. avium* produce nectar and pollen simultaneously (Schindler et al. 2025), making pollen-microbe interactions within the nectar likely (e.g., Figure 1).

Replicates of strain specific microbe-pollen-nectar inoculations and their no-microbe controls (comprising sterile nectar-pollen solutions) were incubated for 60 minutes following Ekemezie et al. (2025). Replicates were incubated at either 20, 25, 30, 35, or 40°C, corresponding to an ecologically realistic gradient of temperatures within which microbe-pollen interactions might be expected. After 60 min, solutions were gently inverted to evenly suspend pollen and microbes and 10 μL aliquots from each replicate were examined at 400×. The number of intact, germinated, and burst pollen grains were counted via hemocytometer. Pollen was considered to have germinated if a pollen tube was visibly protruding from the exine; a pollen grain was considered to have burst if protoplasm was discharged from the exine or if the exine was in pieces (following Christensen et al. 2021; Ekemezie et al. 2025). Although we anticipated assessing changes in pollen germination following Ekemezie et al. (2025), on average a very small percentage of pollen grains germinated among microbial treatments and thus we henceforth only analyze patterns of pollen bursting.

### Experiment 2: Do temperature-dependent pollen-microbe interactions within nectar influence bee behavior?

Here we tested how pollen-microbe interactions influenced by incubation temperature subsequently affected bumble bee nectar foraging behavior. Following results of experiment 1, we selected the three microbial strains that showed temperature-dependent interactions with pollen (bacteria: *A. nectaris*, *L. timberlakei*; yeast: *W. nectarea*) and used 191 flower-naïve workers from lab-reared common eastern bumble bees (*Bombus impatiens*) from four commercially obtained colonies (Plant Products: Biobest Group, Canton, MI, USA). Following Russell et al. (2017), each colony was maintained on 20% sucrose solution by w/v from artificial feeders within enclosed foraging arenas (LWH: 82 × 60 × 60 cm) set to a 14 h:10 h light: dark cycle. Each foraging arena contained two artificial feeders. Each feeder’s plastic lid was half blue and half yellow to familiarize foraging bees with these colors. Pulverized honeybee-collected pollen (Koppert Biological Systems) was deposited within colony boxes for their protein source (2 g / day).

To identify appropriate test subjects and accustom bees to foraging for nectar on our experimental setup, twice a week we returned all bees to their colonies from the foraging arenas and set up a 5 × 4 horizontal array of equal numbers of cleaned (wiped with 70% ethanol between trials and air dried) yellow and blue colored plastic flowers on a foraging arena’s floor (20 flowers total). Each flower received a new disposable artificial nectary (1 cm^2^ sections of a PTFE sheet; Amazon Parts & Accessories), onto the center of which 10 µL of sterile artificial nectar solution was added (20% w/v to encourage bees to sample flowers until satiety). Nectaries were refilled as they were depleted. We considered bees appropriate for experiments when they foraged on the plastic flowers and thus marked them with non-toxic oil markers (Sharpie, CA) and returned them to their colonies.

To prepare microbes for behavioral trials, we cultured strains as in experiment 1, but purged media using sterile saline (8.5% NaCl) to suspend further microbial growth. Strains were stored at 4°C for up to 5 days for behavioral trials and regrown weekly from the parent stock. Prior to behavioral trials each day, a subset of stored strain replicates (4 x 10^4^ yeast cells/µL or 1.2 x 10^6^ bacterial cells/µL) were purged of saline using artificial nectar solution (20% sucrose w/v), to which we added live cherry pollen (116 pollen grains/µL, as in experiment 1), which bumble bees also readily collect (Russell et al. 2017). Microbe strain-pollen-nectar inoculations and no-microbe no-pollen controls (20% w/v sterile nectar; to maximize chances of observing effects on bee behavior) were incubated for 60 minutes at either 20, 30, or 40° C and then stored at 4°C until commencing a behavioral trial that same day.

To assess how microbe-pollen interactions at different incubation temperatures subsequently affected bee foraging behavior, we divided marked flower-naïve bees among three inoculation treatment groups, each with three incubation treatment groups (see previous paragraph) and two sub-treatments each. At least two bumble bee colonies were equally represented per treatment and sub-treatment. Across all trials we set up a 5 × 4 array of 20 yellow and blue colored plastic flowers on the test arena floor (as above). Each flower received a disposable artificial nectary with 3 µL of sterile artificial nectar solution (20% w/v). The three inoculation treatment groups differed in terms of which microbial strain was present (*A. nectaris*, *L. timberlakei*, or *W. nectarea*). The sub-treatments differed in terms of which one of the two flower colors (i.e., flower types) offered nectar with pollen and microbes versus sterile nectar. The flower color type that offered the pollen-microbe-nectar solution was systematically alternated between behavioral trials. We used two flower colors in each array to facilitate bee choice among corresponding nectar types (i.e., by associating a given flower color with the presence or absence of the pollen-microbe-nectar solution; bumble bees rapidly learn simple flower color-nectar reward associations – Guiraud et al. 2025). We periodically switched among incubation treatments across behavioral trials to control for potential effects of time and day. All behavioral trials took place at ∼23°C.

To initiate a behavioral trial, freshly cleaned flowers and nectaries were set up and a single marked worker bee was gently captured from the foraging arena using a 40 dram vial (Bioquip, CA) and immediately released in the center of the test arena following Russell et al. (2017). We recorded three flower visiting behaviors: ‘landing’, when the bee visited the flower (touched the flower with at least 3 of its legs simultaneously), but did not extend its proboscis into the nectar; ‘tasting’, when the bee visited and extended its proboscis into the nectar only briefly (<<1 second; leaving most of the nectar); and ‘drinking’, when the bee visited and extended its proboscis into the nectar for more than 1 second (removing all of the nectar).

Immediately after each visit that involved drinking, we refilled the artificial nectar with the appropriate nectar solution, such that individual flowers were never depleted during a trial. Stock solutions were frequently mixed during trials to keep pollen and microbes suspended. To ensure trials were comparable, we terminated a trial after the bee made 50 flower visits (or earlier if the bee stopped visiting flowers for 5 minutes). Bees made on average 32 flower visits within their single trial. To terminate a trial, we turned off the overhead arena lights, captured the bee in a vial, and euthanized it to prevent the bee from returning experimental nectar to its colony. After each trial, flowers were wiped clean with 70% ethanol, with used artificial nectaries discarded and replaced. For analyses, we excluded 1 bee that had made just 2 flower visits.

### Statistical analysis

All data were analyzed using R v. 4.6.1 (R Development Team 2026). For figures, we used ggplot2 v. 4.0.4 (Wickham 2016).

For experiment 1, to assess whether incubation temperature affected pollen-microbe interactions within nectar, we specified two generalized additive models (GAMs). As the response variable, we used the (1) proportion of pollen grains in artificial nectar that had burst when microbes were present relative to when they were absent or (2) the proportion of pollen grains that had burst when microbes were absent (no-microbe controls, pooled across each treatment). Each response variable was used in one GAM. We used incubation temperature as the predictor variable, grouped by microbial strain treatment. To accommodate the maximum wiggliness possible across 5 discrete temperature steps, we specified the number of basis functions (k) as 5. We checked model assumptions for GAMs using mgcv v. 1.9-5 package (Wood 2011) via the gam.check and concurvity functions.

For experiment 2, to evaluate whether incubation temperature and microbial strain-pollen-nectar solution affected bee foraging decisions, we specified generalized linear mixed effects models (GLMMs). For each of the three microbial strains we specified a group of four GLMMs. As the response variable, we used the (1) proportion of landings (for a given trial: total visits with landing / total visits with landing plus total visits with drinking), (2) proportion of tasting (for a given trial: total visits with tasting / total flower visits with drinking or tasting), or (3) the proportion of drinking (for a given trial: total visits with drinking / total flower visits). Each response variable was used in one GLMM. Additionally (4), to evaluate whether bees switched to a different flower type while foraging (drinking or tasting), we conducted a GLMM using the proportion of switching to a different flower type compared to the immediate previous visit as the response variable. We used the interaction between incubation temperature and nectar type (sterile nectar vs nectar inoculated with pollen and microbes) as the predictor variable in all models. We included the identity of the bee as a random variable in all models.

For all GLMMs, we considered a binomial family distribution using the glmmTMB function available in glmmTMB v. 1.1.15.2 package (Brooks et al. 2017). To generate p-values, we specified type II Wald χ²-tests via the Anova function available in car v. 3.1-5 package (Fox & Weisberg 2019). If we found an effect of the predictor variable, we used an adjusted Tukey’s post-hoc test to evaluate the difference between the levels of the predictor using the emmeans function available in the emmeans v. 2.0.5 package (Lenth 2026). We calculated effect sizes using the emmeans package and reported Cohen’s d in all cases. We checked model assumptions for GLMMs using DHARMa v. 0.5.1 package (Hartig 2026) and conducted visual diagnostics with sjPlot v. 2.9.0 package (Lüdecke 2025).

## RESULTS

### Effects of environmental temperature on pollen-microbe interactions within nectar differ among microbial strains

Environmental temperature had a strong significant effect on pollen-microbe interactions for half of the strains, such that we observed temperature-dependent effects on pollen bursting within artificial nectar when inoculated with *Acinetobacter nectaris*, *Lactobacillus timberlakei*, or *Wickerhamiella nectarea* (Figure 2a; GAMs; *A. nectaris* inoculation: F_3.931_ = 13.711; *P* < 0.0001; *Candida bombicola* inoculation: F_2.949_ = 1.405; *P* = 0.317; *L. timberlakei* inoculation: F_3.492_ = 4.137; *P* = 0.0021; *Metschnikowia reukaufii* inoculation: F_1.000_ = 0.153; *P* = 0.696; *Pseudomonas lutea* inoculation: F_1.888_ = 1.355; *P* = 0.320; *W. nectarea* inoculation: F_3.494_ = 4.148; *P* = 0.002; deviance explained by model = 36.8%). Although patterns of temperature-dependent pollen bursting differed somewhat among these three microbial taxa, microbially-mediated pollen bursting overall exhibited a mostly bimodal distribution and was highest at lower and intermediate incubation temperatures. In contrast, under sterile nectar conditions, pollen bursting overall trended slightly, but significantly downward with rising temperature and was lowest under intermediate temperature (Figure 2b; F_3.526_ = 2.667; *P* = 0.035; deviance explained by model = 2.56%).

**Figure 2.**
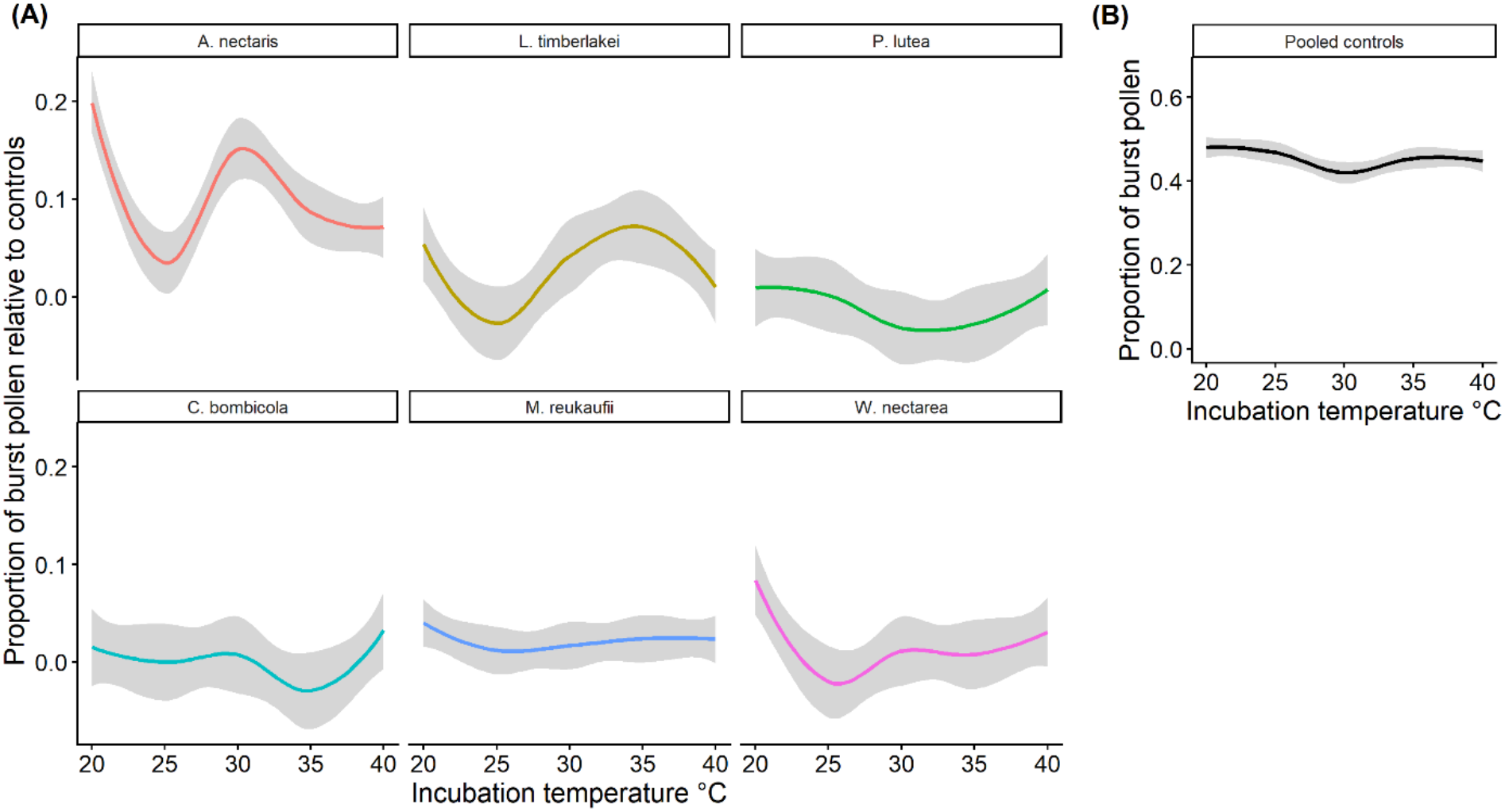
Effect of incubation temperature on the proportion of burst pollen grains when artificial nectar was inoculated with A) live pollen and *A. nectaris*, *L. timberlakei*, *P. lutea*, *M. reukaufii*, *C. bombicola*, or *W. nectarea*, relative to sterile nectar controls to which we only added live pollen. B) Effect of incubation temperature on the proportion of burst pollen grains in controls (sterile nectar) pooled across inoculation treatments. *N* = 15 replicates for each inoculation treatment × each incubation treatment; *N* = 450 total control replicates (pooling 90 replicates per incubation treatment). Lines represent the mean values and shaded regions represent the 95% confidence intervals.

### Bee flower preferences can be influenced by temperature-dependent pollen-microbe interactions

When nectar was inoculated with pollen and microbes (*A. nectaris*, *L. timberlakei*, or *W. nectarea*), bumble bees rejected these artificial flowers (landing on them without drinking or tasting) 1.39 times more frequently than flowers with sterile nectar (GLMMs: Figure 3a; *A. nectaris*-pollen presence effect: χ_1_² = 38.839, *P* < 0.0001; effect size_20°C_ = 0.981; effect size_30°C_ = 0.808; effect size_40°C_ = 0.838; Figure 3b; *L. timberlakei*-pollen presence effect: χ_1_² = 19.109, *P* < 0.0001; effect size_20°C_ = 0.486; effect size_30°C_ = 0.562; effect size_40°C_ = 0.647; Figure 3c; *W. nectarea*-pollen presence effect: χ_1_² = 38.907, *P* < 0.0001; effect size_20°C_ = 0.838; effect size_30°C_ = 1.380; effect size_40°C_ = 0.021). Incubation temperature significantly affected this pattern in the presence of nectar inoculated with the yeast, *W. nectarea*, such that bees exhibited no significant preference when nectar had been incubated at 40°C (GLMMs: Figure 3a; *A. nectaris*-pollen incubation temperature effect: χ_2_² = 1.029, *P* = 0.598; *A. nectaris*-pollen presence × incubation temperature effect: χ_2_² = 0.337, *P* = 0.845; Figure 3b; *L. timberlakei*-pollen incubation temperature effect: χ_2_² = 0.274, *P* = 0.872; *L. timberlakei*-pollen presence × incubation temperature effect: χ_2_² = 0.255, *P* = 0.880; Figure 3c; *W. nectarea*-pollen incubation temperature effect: χ_2_² = 2.062, *P* = 0.357; *W. nectarea*-pollen presence × incubation temperature effect: χ_2_² = 21.752, *P* < 0.0001).

**Figure 3.**
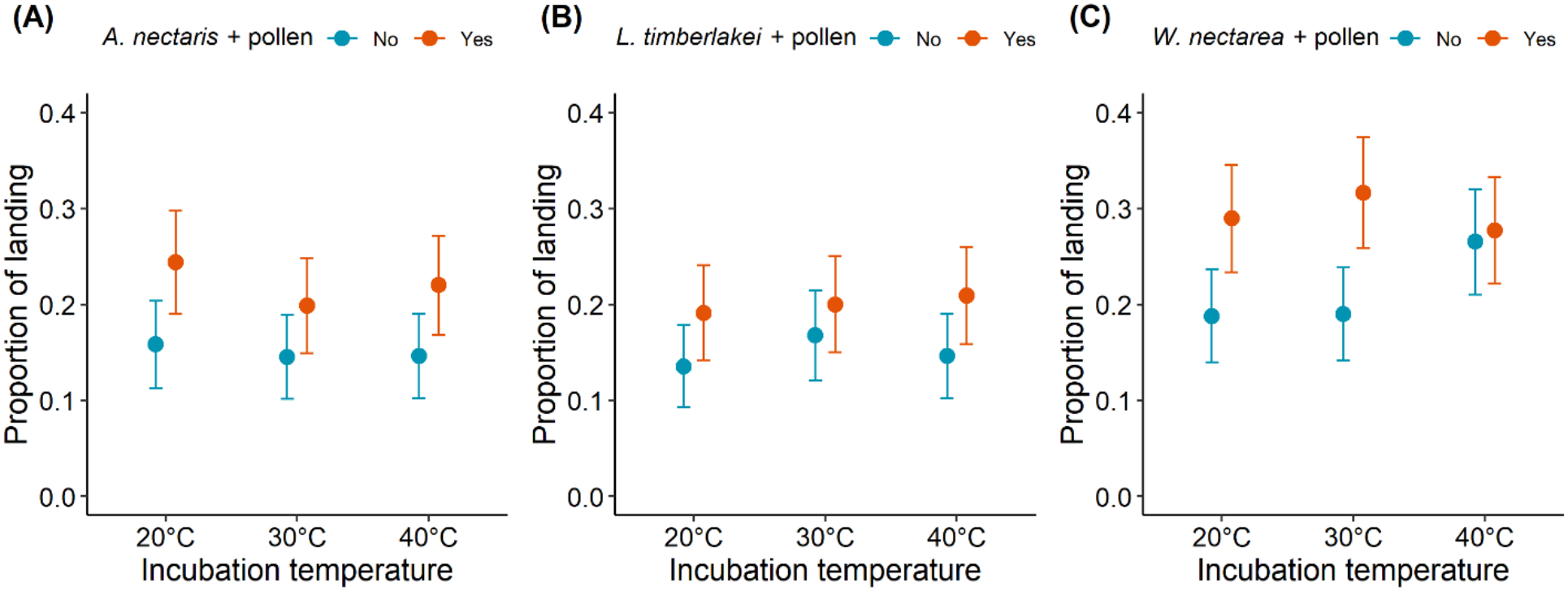
Effect of incubation temperature and pollen-microbe interactions on the proportion of landings (visits without drinking or tasting) by bumble bees (*B. impatiens*) when the inoculating microbe was A) *A. nectaris*, B) *L. timberlakei*, or C) *W. nectarea*). ‘Landing’ was when the bee visited the flower (touched the flower with at least 3 of its legs simultaneously), but did not extend its proboscis into the artificial nectar. For the 20, 30, and 40°C incubation treatments, *N* = 23, 20, and 21 bees (*A. nectaris* inoculation treatment), 21, 21, and 20 bees (*L. timberlakei* inoculation treatment), and 23, 21, and 21 bees (*W. nectarea* inoculation treatment), respectively. Dots represent the mean values and lines represent the standard errors.

Additionally, regardless of incubation temperature, bees rejected nectar with pollen and microbes (bacteria or yeast) 1.41 times more often after tasting it, relative to when tasting sterile nectar (GLMMs: Figure 4a; *A. nectaris*-pollen presence effect: χ_1_² = 25.918, *P* < 0.0001; incubation temperature effect: χ_2_² = 1.741, *P* = 0.419; *A. nectaris*-pollen presence × incubation temperature effect: χ_2_² = 1.095, *P* = 0.578; effect size_20°C_ = 0.736; effect size_30°C_ = 0.926; effect size_40°C_ = 1.179; Figure 4b; *L. timberlakei*-pollen presence effect: χ_1_² = 19.360, *P* < 0.0001; incubation temperature effect: χ_2_² = 0.723, *P* = 0.697; *L. timberlakei*-pollen presence × incubation temperature effect: χ_2_² = 4.459, *P* = 0.108; effect size_20°C_ = 0.266; effect size_30°C_ = 0.831; effect size_40°C_ = 1.097; Figure 4c; *W. nectarea*-pollen presence effect: χ_1_² = 25.831, *P* < 0.0001; incubation temperature effect: χ_2_² = 1.424, *P* = 0.491; *W. nectarea*-pollen presence × incubation temperature effect: χ_2_² = 2.529, *P* = 0.282; effect size_20°C_ = 0.128; effect size_30°C_ = 0.999; effect size_40°C_ = 0.531).

**Figure 4.**
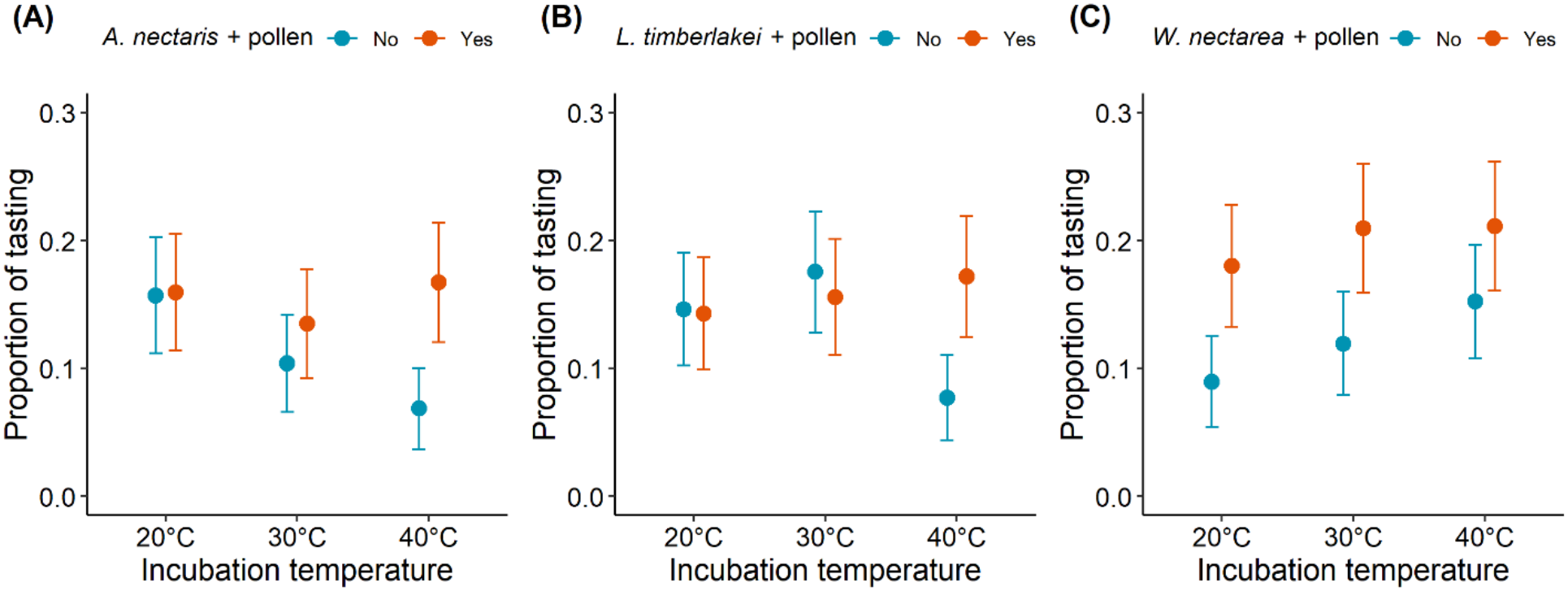
Effect of incubation temperature and pollen-microbe interactions on the proportion of tasting (visits without drinking) by bumble bees (*B. impatiens*) when the inoculating microbe was A) *A. nectaris*, B) *L. timberlakei*, or C) *W. nectarea*). ‘Tasting’ was when the bee visited and extended its proboscis into the artificial nectar only briefly (<<1 second). For the 20, 30, and 40°C incubation treatments, *N* = 23, 20, and 21 bees (*A. nectaris* inoculation treatment), 21, 21, and 20 bees (*L. timberlakei* inoculation treatment), and 23, 21, and 21 bees (*W. nectarea* inoculation treatment), respectively. Dots represent the mean values and lines represent the standard errors.

Finally, bees preferred to drink sterile nectar (without pollen and microbes), overall doing so 1.16 times more often (GLMMs: Figure 5a; *A. nectaris*-pollen presence effect: χ_1_² = 62.368, *P* < 0.0001; effect size_20°C_ = 1.038; effect size_30°C_ = 0.931; effect size_40°C_ = 0.960; Figure 5b; *L. timberlakei*-pollen presence effect: χ_1_² = 32.641, *P* < 0.0001; effect size_20°C_ = 0.415; effect size_30°C_ = 0.658; effect size_40°C_ = 0.837; Figure 5c; *W. nectarea*-pollen presence effect: χ_1_² = 50.479, *P* < 0.0001; effect size_20°C_ = 0.937; effect size_30°C_ = 1.222; effect size_40°C_ = 0.102). Once again, incubation temperature significantly affected this pattern in the presence of nectar inoculated with the yeast, *W. nectarea*, such that 40°C incubation resulted in no significant difference in preference (GLMMs: Figure 5a; *A. nectaris*-pollen incubation temperature effect: χ_2_² = 1.434, *P* = 0.488; *A. nectaris*-pollen presence × incubation temperature effect: χ_2_² = 0.145, *P* = 0.930; Figure 5b; *L. timberlakei*-pollen incubation temperature effect: χ_2_² = 0.369, *P* = 0.832; *L. timberlakei*-pollen presence × incubation temperature effect: χ_2_² = 2.366, *P* = 0.306; Figure 5c; *W. nectarea*-pollen incubation temperature effect: χ_2_² = 2.378, *P* = 0.305; *W. nectarea*-pollen presence × incubation temperature effect: χ_2_² = 17.730, *P* = 0.00014).

**Figure 5.**
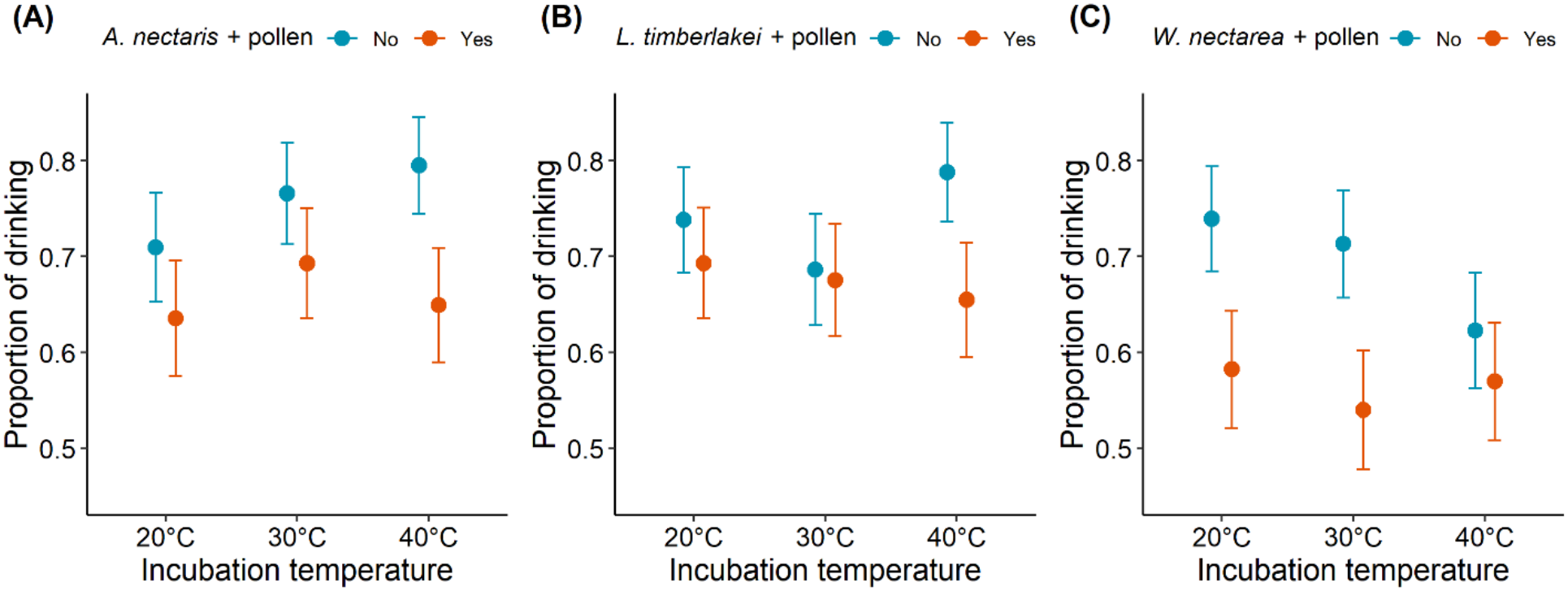
Effect of incubation temperature and pollen-microbe interactions on the proportion of drinking by bumble bees (*B. impatiens*) when the inoculating microbe was A) *A. nectaris*, B) *L. timberlakei*, or C) *W. nectarea*). ‘Drinking’ was when the bee visited and extended its proboscis into the artificial nectar for more than 1 second, removing all of the nectar. For the 20, 30, and 40°C incubation treatments, *N* = 23, 20, and 21 bees (*A. nectaris* inoculation treatment), 21, 21, and 20 bees (*L. timberlakei* inoculation treatment), and 23, 21, and 21 bees (*W. nectarea* inoculation treatment), respectively. Dots represent the mean values and lines represent the standard errors.

### Bee movement between flower types can be affected by temperature-dependent pollen-microbe interactions

The likelihood of switching to a different flower type was significantly affected by microbes and pollen in the nectar, with bees overall switching 1.57 times more frequently from flowers with pollen and microbes in their nectar to those without (GLMMs: Figure 6a; *A. nectaris*-pollen presence effect: χ_1_² = 18.625, *P* < 0.0001; effect size_20°C_ = 0.981; effect size_30°C_ = 0.808; effect size_40°C_ = 0.838; Figure 6b; *L. timberlakei*-pollen presence effect: χ_1_² = 70.972, *P* < 0.0001; effect size_20°C_ = 1.082; effect size_30°C_ = 1.214; effect size_40°C_ = 0.908; Figure 6c; *W. nectarea*-pollen presence effect: χ_1_² = 38.957, *P* < 0.0001; effect size_20°C_ = 1.067; effect size_30°C_ = 0.273; effect size_40°C_ = 1.918). However, this pattern mostly depended on incubation temperature (GLMMs: Figure 6a; *A. nectaris*-pollen incubation temperature effect: χ_2_² = 1.915, *P* = 0.384; *A. nectaris*-pollen presence × incubation temperature effect: χ_2_² = 6.500, *P* = 0.039; Figure 6b; *L. timberlakei*-pollen incubation temperature effect: χ_2_² = 5.510, *P* = 0.064; *L. timberlakei*-pollen presence × incubation temperature effect: χ_2_² = 0.979, *P* = 0.613; Figure 6c; *W. nectarea*-pollen incubation temperature effect: χ_2_² = 0.025, *P* = 0.988; *W. nectarea*-pollen presence × incubation temperature effect: χ_2_² = 18.734, *P* < 0.0001). Bees were more likely to switch from flowers inoculated with *A. nectaris* when incubation temperature was higher; for *L. timberlakei* and *W. nectarea*, the difference in switching for inoculated vs sterile flowers was weakest when incubated at intermediate temperature.

**Figure 6.**
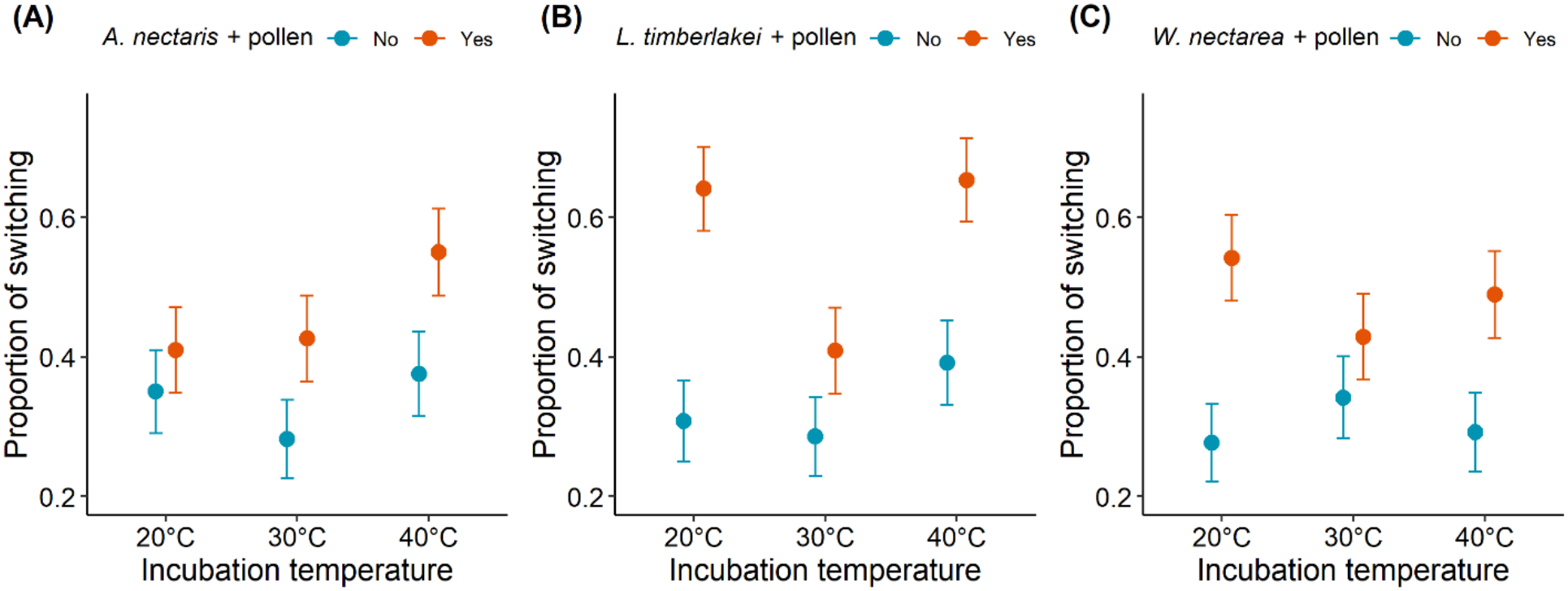
Effect of incubation temperature (20, 30, or 40°C) and pollen-microbe interactions on the proportion of switching to a different flower type (one with versus without pollen and microbes in its nectar) by bumble bees (*B. impatiens*). For the 20, 30, and 40°C incubation treatments, *N* = 23, 20, and 21 bees (*A. nectaris* inoculation treatment), 21, 21, and 20 bees (*L. timberlakei* inoculation treatment), and 23, 21, and 21 bees (*W. nectarea* inoculation treatment), respectively. Dots represent the mean values and lines represent the standard errors.

## DISCUSSION

Mutualisms often involve simultaneous interactions between multiple partners, which can make the effects of environmental perturbation difficult to predict (Fonturbel et al. 2018; Magnoli et al. 2022). In this study we asked whether the effects of short-term temperature variation on pollen-microbe interactions within floral nectar had predictable consequences for how bees interacted with flowers. Because microbial metabolism depends on consumption of amino acids (Rering et al. 2020; Vanette 2020; Sanchez et al. 2025), we hypothesized that the strongest effects on bumble bee nectar foraging behavior would occur when yeast and bacteria best stimulated amino acid rich pollen grains to burst within nectar (Figure 1). We found that for half of the nectar associated microbial taxa, environmental temperature affected the degree to which microbes were able to burst pollen within nectar. Patterns of pollen bursting across the temperature gradient were not linear and these patterns also differed substantially among microbial taxa, suggesting that mechanisms used to interact with pollen might differ among microbial taxa. Effects of inoculation temperature on microbe-pollen interactions also cascaded to bee behavior. However, although bee responses to nectar inoculated with microbes and pollen often differed substantially depending on the inoculation temperature of the nectar, these effects overall were not cleanly aligned with our hypothesis. Altogether, in addition to oft-studied direct effects of climate change on plant-pollinator interactions, indirect effects mediated via yeast and bacterial associates of flowers are likely strong and widespread (Rebolleda-Gomez et al. 2019; Russell & McFrederick 2022a,b).

Changes in pollinator behavior often affect opportunities for pollen acquisition and transfer among flowers and thus plant fitness (Minnaar et al. 2019; Russell et al. 2021; Martin et al. 2022; Fox et al. 2026). For instance, pollinators that make more successive visits to conspecific flowers (i.e., greater floral fidelity) tend to be more effective pollinators (Chittka et al. 1999; Brosi & Briggs 2013; Papaj & Russell 2024). Overall, we found that bumble bee floral fidelity was strongly affected by temperature-dependent microbe-pollen interactions. However, how temperature indirectly affected patterns of floral fidelity also depended on the type of microbe used to inoculate floral nectar. Fidelity to flowers inoculated with *A. nectaris* and pollen decreased with increasing inoculation temperature and, accordingly, reduced pollen bursting. Conversely, floral fidelity was highest at the intermediate inoculation temperature for flowers inoculated with pollen and *L. timberlakei* or *W. nectarea*, when pollen bursting was reduced. These contrasting outcomes might reflect the capacity of each microbial taxon to stimulate pollen bursting, given that pollen amino acids often have concentration-dependent effects on pollinator behavior (Roubik et al. 1995; Petanidou et al. 2006; Reynolds 2015). Potentially consistent with this, *A. nectaris* stimulated a much greater proportion of pollen to burst than either *L. timberlakei* or *W. nectarea* at nearly all temperatures tested. Alternatively or additionally, these outcomes could reflect differences in the types, amounts, and proportions of compounds produced or metabolized from pollen by each microbial strain (Rering et al. 2018, 2020; Yang et al. 2019; Vannette et al. 2026). Considering that nectar microbial communities are often species poor and can consist of just one or a few dominant microbial taxa (Herrera et al. 2009; Russell & McFrederick 2022a; Martin et al. 2022; Álvarez-Pérez et al. 2024), our findings highlight the importance of considering the effects of taxonomically diverse flower microbial associates.

Considering that changes in pollinator preference and decisions to collect floral rewards not only affect pollen movement (Cullen et al. 2021; Francis et al. 2021), but also energetic return during foraging, our results also have implications for pollinator health (Martin et al. 2022).

Temperature of nectar inoculation had a modest influence on subsequent bumble bee foraging decisions. In fact, we only observed effects of inoculation temperature in the case of the nectar yeast, *W. nectarea*, such that at the highest inoculation temperature (when bursting of pollen was reduced), bumble bees showed no preference for sterile versus inoculated nectar. Consequently, while we did not uniformly detect indirect effects of inoculation temperature on how bees interacted with microbe-inoculated flowers across microbial taxa, such effects are clearly possible. Our results thus partially corroborate work by Russell & McFrederick (2022a), which found that much longer durations of temperature change can affect nectar-bacteria-pollinator interactions. Accordingly, one possible reason for the muted effects in our study is that the short duration of temperature changes precluded substantial accumulation of microbial metabolites.

Overall, bumble bees strongly avoided tasting or drinking nectar from flowers inoculated with pollen and common nectar-associated microbes, regardless of inoculation temperature or microbial strain. These results align with many prior studies showing that nectar microbes often negatively influence pollinator preferences by producing metabolites that reduce nectar quality (e.g., Good et al. 2014; Rering et al. 2018). Presumably, reduced metabolic activity of the yeast *W. nectarea* at higher temperature, as evidenced by reduced pollen bursting, resulted in the production of fewer aversive metabolites. Why then did bees still respond negatively to *A. nectaris* and *L. timberlakei* even when inoculation temperature reduced the metabolic activity of these bacteria? Pollinators such as bees typically treat nectar bacteria as more aversive than nectar yeast (e.g., Vannette et al. 2013; Yang et al. 2019; Jacquemyn et al. 2021), suggesting a low tolerance for bacterial metabolites. Likewise, perhaps pollinators generally respond more flexibly to nectar yeast, although future work will be required to address these possibilities.

Our findings also shed light on how diverse microbial taxa successfully colonize floral nectar and their resiliency in a changing climate. Nectar is often considered to be a challenging environment for bacteria and yeast due to the presence of antimicrobial compounds, high osmolarity due to high sugar content, and low amino acid content (Herrera et al. 2010; Lievens et al. 2015; Schmitt et al. 2021; Landucci & Vannette 2025). Pollen that falls into nectar is thought to be an ubiquitous potential source of amino acids for microbes (Herrera 2017; Christensen et al. 2021), but to our knowledge, stimulation of pollen pseudogermination and bursting by nectar microbiota to access pollen amino acids has only been studied in the taxon *Acinetobacter* (Christensen et al. 2021; Kato et al. 2026). We were surprised to find that only some of the common nectar microbial taxa stimulated pollen bursting in this study, though it is possible that we simply did not give other microbial taxa a long enough period of incubation before characterizing effects on pollen. Alternatively, potentially non-bursting microbial taxa use different mechanisms to access pollen nutrients (Kato et al. 2026) or in natural conditions might even engage in cross-feeding from pollen-bursting taxa to acquire necessary nutrients (Álvarez-Pérez et al. 2019). Additionally, we predicted that nectar yeast would be able to stimulate pollen bursting at higher environmental temperatures than nectar bacteria. Although we found no corroborating evidence, this result should be interpreted with caution given the limited number of microbial strains considered. Tentatively consistent with our prediction that faster bacterial metabolic processes would enable them to more readily burst pollen, more bacterial strains than yeast strains stimulated pollen to burst. Clearly much work remains to characterize such patterns and their consequences for plant-pollinator interactions.

In conclusion, we suggest that short-term changes in environmental temperature may be particularly likely to affect ecological interactions that involve microbial associates. Microbial metabolisms respond quickly to changes in temperature and thus have the capacity to rapidly affect cues, signals, and the quality of resources used by interacting animal and plant partners (Christensen et al. 2021; Russell & McFrederick 2022a,b; Martin et al. 2022). Furthermore, as we find here, such effects can persist and have consequences for plant-pollinator interactions even after temperatures have returned to a baseline. Russell & McFrederick (2022a) found that an initially elevated temperature resulted in increased abundance of nectar bacteria and alterations to nectar sugars, which resulted in increased consumption of inoculated nectar by bumble bees. Extrapolating from this foundational work, it is likely that microbially-mediated effects on bee behavior in our study were a direct result of modified nectar sugars and metabolites associated with microbes and burst pollen, considering that the short duration of our temperature treatments makes changes in microbial abundance unlikely. Additionally, an important missing piece of the pollen-microbe-flower story is how plant taxonomic variation affects such interactions. While natural germination processes of live pollen are often strongly temperature dependent (Hedhly et al. 2005; Zebro et al. 2023; Liu et al. 2023), the cherry pollen used in our study showed only modest responses to incubation temperature, likely limiting the scale of temperature-dependent pollen-microbe interactions. Finally, while our work hints at consequences for pollinator-mediated pollination success, future empirical studies are needed (see Russell & McFrederick 2022b). Given that the occurrence of extreme day-to-day temperature changes is only expected to increase as climate change intensifies (Perkins-Kirkpatrick & Lewis 2020; Liu et al. 2026), it seems ever more important to understand potential effects of microbial associates on diverse ecological interactions.

## Supporting information

Supplementary GLMM Results Tables

Pollen bursting controls data

Pollen and microbe treatments data

Acinetobacter nectaris behavior data

Lactobacillus timberlakei behavior data

Wickerhamiella nectarea behavior data

R analysis script for bee behavior

R analysis script for pollen bursting

## ACKNOWLEDGEMENTS

We are grateful to Biobest for bee colonies, Pollen Collection and Sales for discounts on live pollen, Amanda Vieira da Silva for consultation on R script, and Russell lab members for discussion. We acknowledge this work was performed on unceded traditional territory of the Kiikaapoi, Sioux, and Osage. This project was partially supported by a graduate research grant from the Missouri State University Graduate College and the Missouri Space Grant internship program. No Artificial Intelligence Generated Content (AIGC) tools were used in developing any portion of this manuscript.

## AUTHOR CONTRIBUTIONS

KNE, OVP, and ALR conceived and designed the experiments. KNE, OVP, and ALR acquired the funding. KNE, OVP, KWL, JKN, SLM, TAH, JBL, NUS, and ALR performed the experiments and collected the data. KNE and ALR analyzed the data. KNE and ALR wrote the original draft of the manuscript; other authors provided editorial advice.

## DATA AVAILABILITY

The datasets and R script files supporting this article are available as electronic supplementary material.

## ETHICS APPROVAL

All bumble bee experimentation was carried out in accordance with the legal and ethical standards of the USA.

