## Supplementary GLMM Results Tables for "Heat of the moment: Cascading effects of short-term temperature variation on flower-microbe-bee interactions"

**Table S1-3.** Estimates of generalized linear mixed models (GLMM) describing bumble bee (*Bombus impatiens*) behavior on artificial flowers with or without microbes and pollen in their nectar. ‘Landing’ was when the bee visited the flower (touched the flower with at least 3 of its legs simultaneously), but did not extend its proboscis into the artificial nectar. ‘Tasting’ was when the bee visited and extended its proboscis into the artificial nectar only briefly (<<1 second). ‘Drinking’ was when the bee visited and extended its proboscis into the artificial nectar for more than 1 second, removing all of the nectar. ‘Switching’ was when the bee switched to a different flower type (one with versus without pollen and microbes in its nectar).

| **Models for *A. nectaris*** | **χ^2^** | **df** | **p-value** |
| --- | --- | --- | --- |
| *Proportion of landing* | | | |
| Microbe and pollen effect  Temperature effect  Microbe and pollen × Temperature effect | 38.839  1.029  0.337 | 1  2  2 | <0.0001  0.598  0.845 |
| *Proportion of tasting* | | | |
| Microbe and pollen effect  Temperature effect  Microbe and pollen × Temperature effect | 25.918  1.741  1.095 | 1  2  2 | <0.0001  0.419  0.578 |
| *Proportion of drinking* | | | |
| Microbe and pollen effect  Temperature effect  Microbe and pollen × Temperature effect | 62.368  1.434  0.145 | 1  2  2 | <0.0001  0.488  0.930 |
| *Proportion of switching* | | | |
| Microbe and pollen effect  Temperature effect  Microbe and pollen × Temperature effect | 18.625  1.915  6.500 | 1  2  2 | <0.0001  0.384  0.039 |

| **Models for *L. timberlakei*** | **χ^2^** | **df** | **p-value** |
| --- | --- | --- | --- |
| *Proportion of landing* | | | |
| Microbe and pollen effect  Temperature effect  Microbe and pollen × Temperature effect | 19.109  0.274  0.255 | 1  2  2 | <0.0001  0.872  0.880 |
| *Proportion of tasting* | | | |
| Microbe and pollen effect  Temperature effect  Microbe and pollen × Temperature effect | 19.360  0.723  4.459 | 1  2  2 | <0.0001  0.697  0.108 |
| *Proportion of drinking* | | | |
| Microbe and pollen effect  Temperature effect  Microbe and pollen × Temperature effect | 32.641  0.369  2.366 | 1  2  2 | <0.0001  0.832  0.306 |
| *Proportion of switching* | | | |
| Microbe and pollen effect  Temperature effect  Microbe and pollen × Temperature effect | 70.972  5.510  0.979 | 1  2  2 | <0.0001  0.064  0.613 |

| **Models for *W. nectarea*** | **χ^2^** | **df** | **p-value** |
| --- | --- | --- | --- |
| *Proportion of landing* | | | |
| Microbe and pollen effect  Temperature effect  Microbe and pollen × Temperature effect | 38.907  2.062  21.752 | 1  2  2 | <0.0001  0.357  <0.0001 |
| *Proportion of tasting* | | | |
| Microbe and pollen effect  Temperature effect  Microbe and pollen × Temperature effect | 25.831  1.424  2.529 | 1  2  2 | <0.0001  0.491  0.282 |
| *Proportion of drinking* | | | |
| Microbe and pollen effect  Temperature effect  Microbe and pollen × Temperature effect | 50.479  2.378  17.730 | 1  2  2 | <0.0001  0.305  <0.0002 |
| *Proportion of switching* | | | |
| Microbe and pollen effect  Temperature effect  Microbe and pollen × Temperature effect | 38.957  0.025  18.734 | 1  2  2 | <0.0001  0.988  <0.0001 |
